# Differential associations of human dopamine D1 and D2 receptors with working memory and episodic long-term memory

**DOI:** 10.64898/2026.12.07.772030

**Authors:** Lars Stiernman, Jarkko Johansson, Robin Pedersen, Nina Karalija, Katrine Riklund, Lars Bäckman, Martin Lövdén, Ulman Lindenberger, Alireza Salami, Lars Nyberg

## Abstract

Dopamine D1- and D2-like receptors are central to models of memory and plasticity, but it remains unclear whether they are differentially associated with *working memory* (WM) and *episodic long-term memory* (EM). We combined voxelwise [¹¹C]SCH23390 D1R PET data from 84 adults (mean age 65.5 years, range 51–78; 42 women) and [¹¹C]raclopride D2R PET data from 180 adults (mean age 66.2 years, range 64–68; 81 women), for a total sample of 264. The cohorts were closely harmonized: participants were recruited from the same geographical region, scanned using the same PET and MRI systems, and assessed with identical WM and EM test batteries, with no significant cohort differences in task performance. Using multigroup behavioral partial least squares, we examined receptor-cognition covariance separately in the striatum, prefrontal cortex, medial temporal lobe, and a joint mask encompassing all three systems. All four analyses identified significant latent variables (permutation *P* ≤ 0.012), accounting for 41.1-67.9% of the cross-block covariance. Correlations between the resulting receptor-specific brain scores and task performance revealed partly distinct patterns. In the striatum, D1R was associated with both WM and EM (*r* = 0.10-0.15), whereas D2R was more selectively associated with EM (*r* = 0.10-0.19). In the prefrontal and joint analyses, D1R was associated with WM (*r* = 0.18–0.22), whereas D2R was associated with EM (r = 0.12-0.24). In the medial temporal lobe, D2R was associated with EM (*r* = 0.18–0.26), whereas D1R associations were weak. Complementary analyses in 20 participants scanned with both tracers showed moderate-to-strong D1R-D2R correlations of comparable magnitude in striatal (r = 0.59–0.84) and extrastriatal (r = 0.75–0.85) regions (all *P* ≤ 0.0061). These large-scale human PET findings reveal partly distinct and distributed receptor-cognition patterns, where D1R was preferentially associated with WM in corticostriatal circuits, whereas D2R was associated with EM across striatal, prefrontal and medial temporal regions, consistent with a role in hippocampus-dependent long-term memory processes. Thus, receptor subtype distinguishes how dopamine receptor availability relates to working and episodic memory across the human brain.

**Abbreviated summary:** Using positron emission tomography in 264 adults, the authors show that dopamine D1 receptor availability is preferentially associated with working memory in corticostriatal circuits, whereas dopamine D2 receptor availability is associated with episodic memory across striatal, prefrontal and medial temporal regions, distinguishing distributed receptor-memory associations in the human brain.

## Introduction

Dopamine (DA) is a major neurotransmitter in the human brain.^1^ DA shapes cognition through multiple receptor systems. Within corticostriatal circuits, D1 receptors (D1R) and D2 receptors (D2R) are preferentially associated with the direct (“Go”) and indirect (“No-Go”) pathways and with complementary mechanisms that support stability and flexibility of neural representations.^2,3^ Yet it remains unclear whether this receptor-level differentiation translates into distinct components of the broader memory system. Here, we asked whether D1R and D2R availability show differential associations with *working memory* (WM) and *episodic long-term memory* (EM) within the dopamine-rich striatum and whether such differentiation extends to prefrontal and medial temporal systems.

WM refers to processes that support the ability to maintain and update information, such as when solving complex multiplication tasks. The striatum supports WM through interactions with the cortex.^4,5^ Pharmacological D1R agonism has been found to improve delayed match-to-sample performance in humans,^6–8^ consistent with a role of D1R in maintaining active WM representations over time. D2R antagonism abolishes the flexibility-enhancing effects of bromocriptine, supporting a role of D2R in flexible updating of WM content.^3,6,9–11^ Thus, D1R and D2R may contribute to complementary operations (i.e. stability and flexibility) that jointly support WM.

EM refers to encoding, storage, and retrieval of information about personally experienced events.^12^ Striatal DA can affect EM performance through novelty and reward processing.^13^ In addition, DA input from the ventral tegmental area to the hippocampus in the medial temporal lobe (MTL) is critical for EM by affecting consolidation of newly formed memory traces.^14,15^ Long-term potentiation (LTP) supports the strengthening and persistence of memory traces, whereas long-term depression (LTD) weakens synaptic connections.^16,17^ D1R activation has most consistently been linked to facilitation of LTP and D2R signaling to LTD.^18–20^ These receptor-level mechanisms do not map trivially onto cognitive domains: WM requires both maintenance and updating, whereas EM depends on multiple dopaminergic processes during encoding, consolidation, and retrieval.

Human PET studies provide unique in vivo information about how individual differences in D1R and D2R availability relate to WM and EM. Existing studies support a role of DA receptors in both domains,^21–28^ but receptor- and region-specific contributions remain unclear. In 181 healthy adults, we previously found that caudate and hippocampal D2R availability was associated with EM but not WM.^29^ In a separate study of 180 adults, the 113 participants older than 40 years showed a strong association between caudate D1R availability and memory performance.^28^ However, that study used a composite score spanning three WM and three EM tasks, precluding assessment of whether the association was preferential to WM, EM, or their shared variance.

In the present study, we jointly analyzed data from our large-scale human PET studies measuring D1R availability with [¹¹C]SCH23390^30^ and D2R availability with [¹¹C]raclopride.^31^ Both studies targeted the same population, used the same PET scanner, and administered identical cognitive test batteries, providing a strong basis for comparing receptor–cognition patterns. Extrastriatal D2R density is substantially lower than striatal density,^32^ and the reliability and validity of extrastriatal [¹¹C]raclopride quantification remain debated.^33,34^ Other studies have reported good-to-high long-term test–retest reliability,^35,36^ and multivariate modeling has identified a dimensional and anatomical organization of [¹¹C]raclopride binding that conforms to known dopaminergic pathways^37^ and post-mortem D2R distributions.^32^ Importantly, multivariate modeling identifies covariance structure; it does not separate measurement error from biological variance. As a complementary analysis, distinct from the receptor–cognition analyses, we used a rare subset of participants with both [¹¹C]raclopride and [¹¹C]SCH23390 PET data to quantify regional D1R–D2R correspondence. This analysis examined whether D1R and D2R availability covaried across individuals and whether the strength of this correspondence differed between striatal and extrastriatal regions.

Our primary analyses addressed a separate question: how regional D1R and D2R availability covaried with memory performance. We conducted multigroup behavioral partial least squares (PLS) analyses,^38^ beginning with the striatum, where both [11C]raclopride and [11C]SCH23390 have strong measurement properties. We then extended the analysis to two extrastriatal systems central to the memory function, PFC and MTL, to determine whether receptor-specific associations observed in the striatum generalized to or differed across these regions. Finally, we conducted a joint striatum-PFC-MTL analysis to characterize receptor-cognition associations across the broader circuitry.^39,40^ Striatal and PFC salience patterns were also evaluated in relation to established functional-network parcellations ^41–45^.

## Materials and methods

### Sample characteristics

The two imaging samples, DYNAMIC for D1R and COBRA for D2R, included in the current study, have been described in detail elsewhere.^30,31^ In short, both samples included healthy adults recruited via the population registry in the municipality of Umeå, Sweden. All participants were free of disorders that could impair brain and cognitive functions (e.g., strokes, neurodegenerative and psychological disorders, diabetes). DYNAMIC included individuals between 20-80 years, whereas COBRA included only individuals between 64 and 68 years of age. To achieve a comparable mean age between cohorts, we included only individuals older than 51 years from the DYNAMIC study. Two individuals were identified as multivariate cognitive outliers using Mahalanobis distance (*P* < 0.005), resulting in the exclusion of one participant from each study. The final sample included 84 DYNAMIC participants (mean age = 65.51 years, range = 51–78) and 180 COBRA participants (mean age = 66.22 years, range = 64–68), yielding a total sample of N = 264.

The complementary dual-tracer subsample comprised 20 DYNAMIC participants who underwent both [¹¹C]SCH23390 and [¹¹C]raclopride PET. Their mean age was 71.95 years (SD = 3.69; range = 65–76 years), and the subsample included 10 women and 10 men. Both studies were approved by the Regional Ethical Review Board in Umeå, Sweden, and the local Radiation Safety Committee. The approval numbers were 2017/248-31 for DYNAMIC^30^ and 2012-57-31M for COBRA^31^. All participants provided written informed consent before testing, and the studies were conducted in accordance with the Declaration of Helsinki.

### Cognitive tasks

Three EM and three WM updating tasks were administered, each with verbal, numerical, or spatial dimensions. The tasks were identical across studies and are described in detail elsewhere.^31^ All task scores were standardized within each cohort, and unit-weighted EM and WM composites were formed by averaging the three corresponding standardized task scores. One participant had missing data for the number–word task, and this value was imputed as the average of that participant’s standardized word-recall and object-position scores.

EM was assessed via word recall, number-word recall and an object-position task. In word-recall task, participants memorized 16 concrete nouns presented for 6 s each (ISI = 1 s) and then freely recalled them in any order by typing the words after the final item. Two test trials followed one practice trial (max = 32). In the number–word task participants memorized eight pairs of two-digit numbers and nouns (e.g., 46 dogs), each shown for 6 s (ISI = 1 s). During recall, nouns were presented in a new order, and participants entered the associated number for each word across two test trials (max = 16). In the object–position task, participants were to learn 12 object–location pairs on a 6×6 grid, each shown for 8 s (ISI = 1 s). At retrieval, objects appeared beside the grid, and participants placed each in its correct location using the mouse across two test trials (max = 24).

WM was evaluated via a letter-updating task, a numerical 3-back task, and a spatial-updating task. During the letter-updating task participants viewed sequences of letters (A–D) presented for 1 s each (ISI = 0.5 s) and continuously updated the three most recent letters in memory. At unpredictable intervals, they typed the last three letters shown. Performance was scored as the total number of correct responses across 16 trials (max = 48). During the numerical 3-back task participants monitored three vertical columns where digits (1–9) appeared sequentially for 1.5 s (ISI = 0.5 s) and indicated whether each digit matched the one shown three positions earlier in the same column. Accuracy across four test trials was summed (max = 108). The spatial-updating task consisted of three 3×3 grids, each containing one object. After the objects disappeared, arrows indicated successive mental shifts of each object’s position. Participants then marked the final locations using the mouse. Accuracy across 10 trials was summed (max = 30).

### Magnetic resonance imaging

MRI scanning for both the D1R and D2R cohorts was performed with a 3T Discovery MR 750 scanner (General Electric) using a 32-channel phased-array head coil. High-resolution anatomical T1-weighted images were acquired with a 3D fast spoiled gradient-echo sequence (176 sagittal slices, slice thickness = 1 mm, repetition time (TR) = 8.2 ms, echo-time (TE) = 3.2 ms, flip angle = 12°, field of view (FOV) = 250 × 250 mm, voxel size = 0.49 x 0.49 x 1 mm). The high-resolution structural images were used in the PET preprocessing pipeline described in the following section.

### Positron emission tomography

PET data for both cohorts were acquired from a Discovery PET/CT 690 (General Electric, WI, US).^31,46^ [^11^C]SCH23390 and [^11^C]raclopride were produced in-house according to Good Manufacturing Practice. To minimize head movements during the imaging session, a thermoplastic mask (Positocasts Thermoplastic; CIVCO medical solutions; IA, US) was individually fitted. Prior to tracer injection, a low-dose CT scan (10 mA, 120 kV, 0.8 s rotation time) was acquired for PET attenuation correction. For the D1R cohort, 350 MBq of [^11^C]SCH23390 was administered as a bolus injection, and subsequently a 60-min dynamic scan was acquired (6×10s 6×20s 6×40s 9×60s 22×120s frames). For the D2R cohort, 250 MBq of [^11^C]raclopride was administered as a bolus injection, and subsequently a 55-min 18-frame dynamic scan was acquired (9×120s 3×180s 3×260s 3×300s frames). Attenuation- and decay-corrected PET images were reconstructed to 47 slices with a 25 cm field-of-view, with a voxel size of 0.98×0.98×3.27 mm^3^. Images were decay-corrected to scan start. The reconstructions were performed using the iterative algorithm VUE Point HD-SharpIR (GE), with 6 iterations, 24 subsets and 3.0mm post filtering.

PET data were processed using Statistical Parametric Mapping (SPM12: Wellcome Trust Centre for Neuroimaging, http://www.fil.ion.ucl.ac.uk/spm/). First, PET data were corrected for head movement by using frame-to-frame image co-registration, and co-registered with T1-weighted MRI data with re-slicing to MR voxel size. FreeSurfer segmentations (version 7.4.1) of the T1-weighted MRI were used for segmenting the cerebellar cortex. Second, voxelwise D1R and D2R *binding-potential* relative to the *non-displaceable uptake* (BP_ND_) data were generated using MRTM2 with fixed k2’ parameter^47^ with cerebellar cortex as reference tissue. A fixed k2’ parameter was estimated using high-binding striatal ROIs, and served to further simplify the model and permit better noise tolerance in voxel-level analysis. Finally, voxelwise D1R and D2R maps were spatially normalized to Montreal Neurological Institute (MNI) space using individual T1-weighted MRI and synthmorph. BP_ND_ maps were smoothed with a 6 mm gaussian kernel.^48^

### Within-subject D1R–D2R correspondence

For the dual-tracer analysis, regional BP_ND_ values were obtained from FreeSurfer-derived anatomical ROIs (version 7.4.1): putamen, caudate, nucleus accumbens, thalamus, hippocampus, anterior cingulate cortex, middle frontal cortex and superior frontal cortex by averaging the left and right hemispheres. Cortical ROIs followed the Desikan-Killiany parcellation ^49^. Within each ROI, raw regional D1R and D2R BP_ND_ values were related using two-sided Pearson correlations.

### Partial least squares

To assess receptor–cognition associations, we applied multigroup behavioral partial least squares (PLS) using the PLS toolbox developed by the Rotman Research Institute.^38^ Four theory-guided models were estimated in the following order: (1) striatum, (2) PFC, (3) MTL, and (4) a joint PFC–striatum–MTL mask. A bilateral PFC mask was constructed from Neuromorphometrics atlas regions by combining the following left and right cortical ROIs: anterior cingulate gyrus (ACgG), anterior orbital gyrus (AOrG), frontal operculum (FO), frontal pole (FRP), medial frontal cortex (MFC), middle frontal gyrus (MFG), superior frontal gyrus medial segment (MSFG), opercular part of the inferior frontal gyrus (OpIFG), orbital part of the inferior frontal gyrus (OrIFG), posterior orbital gyrus (POrG), superior frontal gyrus (SFG), supplementary motor cortex (SMC), and triangular part of the inferior frontal gyrus (TrIFG). A bilateral striatal composite mask was constructed from Neuromorphometrics atlas regions by combining the following left and right ROIs: accumbens area, caudate, and putamen. A bilateral medial temporal lobe (MTL) composite mask was constructed from Neuromorphometrics atlas regions by combining the following left and right ROIs: entorhinal area (Ent), hippocampus, and parahippocampal gyrus (PHG). Finally, a joint PFC–striatum–MTL composite mask was formed by merging their respective regions. The striatum-restricted model tested receptor–cognition patterns where both radioligands have strong measurement properties. The PFC- and MTL-restricted models then assessed whether receptor-specific associations generalized to or differed across these extrastriatal systems. Finally, the joint model characterized shared receptor–cognition covariance across the broader circuitry.^50^ Each region-restricted analysis retained the multivariate nature of PLS by modeling the cooperative contribution of all voxels within the corresponding system.

Brain–behavior associations were examined using multigroup behavioral PLS. Prior to PLS, both voxelwise BP_ND_ maps and cognitive variables were standardized within cohort, and age and sex were regressed out separately within each cohort. The D1R and D2R cohorts were then entered as separate groups within the same PLS model. For each group, the brain matrix consisted of voxelwise residualized BP_ND_ values, and the behavioral matrix contained the same six residualized cognitive measures (three EM and three WM tasks). PLS computes the cross-block covariance between brain and behavioral data and decomposes this matrix using *singular value decomposition* (SVD) into: (1) voxel saliences, describing the spatial pattern of voxels whose BP_ND_ covaries with cognition; (2) behavioral saliences, indicating how the episodic and working memory measures contribute to the multivariate relationship; and (3) *latent variables* (LVs), each summarizing a maximally covarying brain–behavior pattern across groups. For each LV, we report the proportion of total cross-block covariance accounted for by that LV (COV%) as a descriptive measure of the strength of the multivariate brain–behavior relationship. This multigroup approach allows identification of shared covariance structure while enabling interpretation of receptor-specific expression of the brain-behavior relationship in the D1R and D2R cohorts.

The significance of each latent variable was assessed using 10,000 permutation tests, in which the rows of the behavioral matrix were randomly permuted relative to the brain data within each receptor/cohort group, preserving group membership and sample size. *P*-values were defined as the proportion of permuted singular values greater than or equal to the observed singular value, and latent variables were considered statistically significant at *P* < 0.05. The robustness of voxel and behavioral saliences was assessed with 1000 bootstrap resamples, in which participants were resampled with replacement within each receptor/cohort group. *Bootstrap ratios* (BSRs) were computed as the ratio of each salience to its bootstrap-estimated standard error and were interpreted at |BSR| ≥ 1.96 and highlighted more conservatively at |BSR| ≥ 2.81.

### Network-level characterization of PLS brain saliences

To characterise the functional network distribution of the PLS brain saliences, we overlaid the BSR maps of robust LVs from the PFC and striatum, with canonical 7-network parcellations of cortex and striatum.^41,42^ For both PFC and striatum, networks represented were SM, DAN, VAN, limbic, FPN and DMN. For each analysis, voxelwise BSR maps were thresholded at BSR ≥ 2.81, and BSR ≥ 1.96, approximately corresponding to *P* < 0.005 and *P* < 0.05. Within the corresponding masked atlas, for each of the networks, the number of suprathreshold voxels falling in that network were counted. These counts were converted to relative overlap values by expressing, for each network, its suprathreshold voxel count as a percentage of the total number of suprathreshold voxels falling within any atlas network, such that the seven percentages summed to 100% for each analysis. The resulting relative overlap profiles are reported as the distribution of the PLS pattern across large-scale functional networks.

## Results

The analyses included 84 participants from DYNAMIC, comprising the D1R cohort, and 180 participants from COBRA, comprising the D2R cohort (Table 1). The cohorts did not differ significantly in age, sex distribution or performance on any of the six cognitive tasks. DYNAMIC participants had slightly more years of education than COBRA participants. Raw task-score distributions are presented in Supplementary Fig. 1, with detailed task characteristics and within-cohort intercorrelations provided in Supplementary Tables 1 and 2, respectively.

**Table 1.** Demographic characteristics and raw cognitive task scores by cohort.

| **Characteristic** | **DYNAMIC (D1R)** | **COBRA (D2R)** | **Statistic** | ***P*** | **Effect size** |
|---|---|---|---|---|---|
| Participants, n | 84 | 180 |  |  |  |
| Age, years | 65.51 ± 8.16<br>(range 51-78) | 66.22 ± 1.21<br>(range 64-68) | t(84.7) = -0.79 | 0.433 n.s | g = -0.15 |
| Education, years | 14.39 ± 3.96 | 13.25 ± 3.50 | t(145.5) = 2.27 | 0.025* | g = 0.31 |
| Women, n (%) | 42 (50.0%) | 81 (45.0%) | χ<sup>2</sup>(1) = 0.58 | 0.448 n.s | V = 0.05 |
| EM: word recall | 13.63 ± 4.16 | 12.83 ± 4.16 | t(162.4) = 1.45 | 0.149 n.s | g = 0.19 |
| EM: number-word recall | 3.61 ± 2.71 | 3.59 ± 2.44 | t(148.1) = 0.05 | 0.958 n.s | g = 0.01 |
| EM: object-position recall | 12.08 ± 3.73 | 12.26 ± 3.69 | t(160.3) = -0.35 | 0.726 n.s | g = -0.05 |
| WM: letter updating | 32.92 ± 7.76 | 33.42 ± 7.96 | t(165.9) = -0.48 | 0.629 n.s | g = -0.06 |
| WM: numerical 3-back | 74.62 ± 21.55 | 77.53 ± 16.91 | t(132.5) = -1.09 | 0.278 n.s | g = -0.16 |
| WM: spatial updating | 14.38 ± 4.12 | 13.12 ± 6.17 | t(230.4) = 1.96 | 0.052 n.s | g = 0.22 |

Values are mean ± SD unless otherwise indicated. Between-cohort comparisons used Welch’s t tests for continuous variables and Pearson’s chi-square test for sex. Effect sizes are Hedges’ g for continuous variables and Cramér’s V for sex. One COBRA participant had missing word-recall data. EM = episodic long-term memory, WM = working memory.
\* *P* < 0.05

### Striatal and extrastriatal correspondence between D1R and D2R

The complementary dual-tracer analysis included 20 participants with both [¹¹C]SCH23390 and [¹¹C]raclopride PET data. D1R and D2R availability were positively correlated in all eight examined regions: putamen, r =.59; caudate, r =.84; nucleus accumbens, r =.78; thalamus, r =.85; hippocampus, r =.82; anterior cingulate cortex, r =.81; middle frontal cortex, r =.83; and superior frontal cortex, r =.75 (all *P* ≤.0061; Fig. 1). Thus, D1R–D2R correspondence was not systematically weaker in extrastriatal than in striatal regions, showing that the extrastriatal estimates contained systematic between-person variation. At the same time, 27–65% of the variance was unshared between the receptor measures, providing a basis for the subsequent PLS analyses testing whether D1R and D2R availability covaried differently with episodic and working-memory performance.

**Figure 1.**
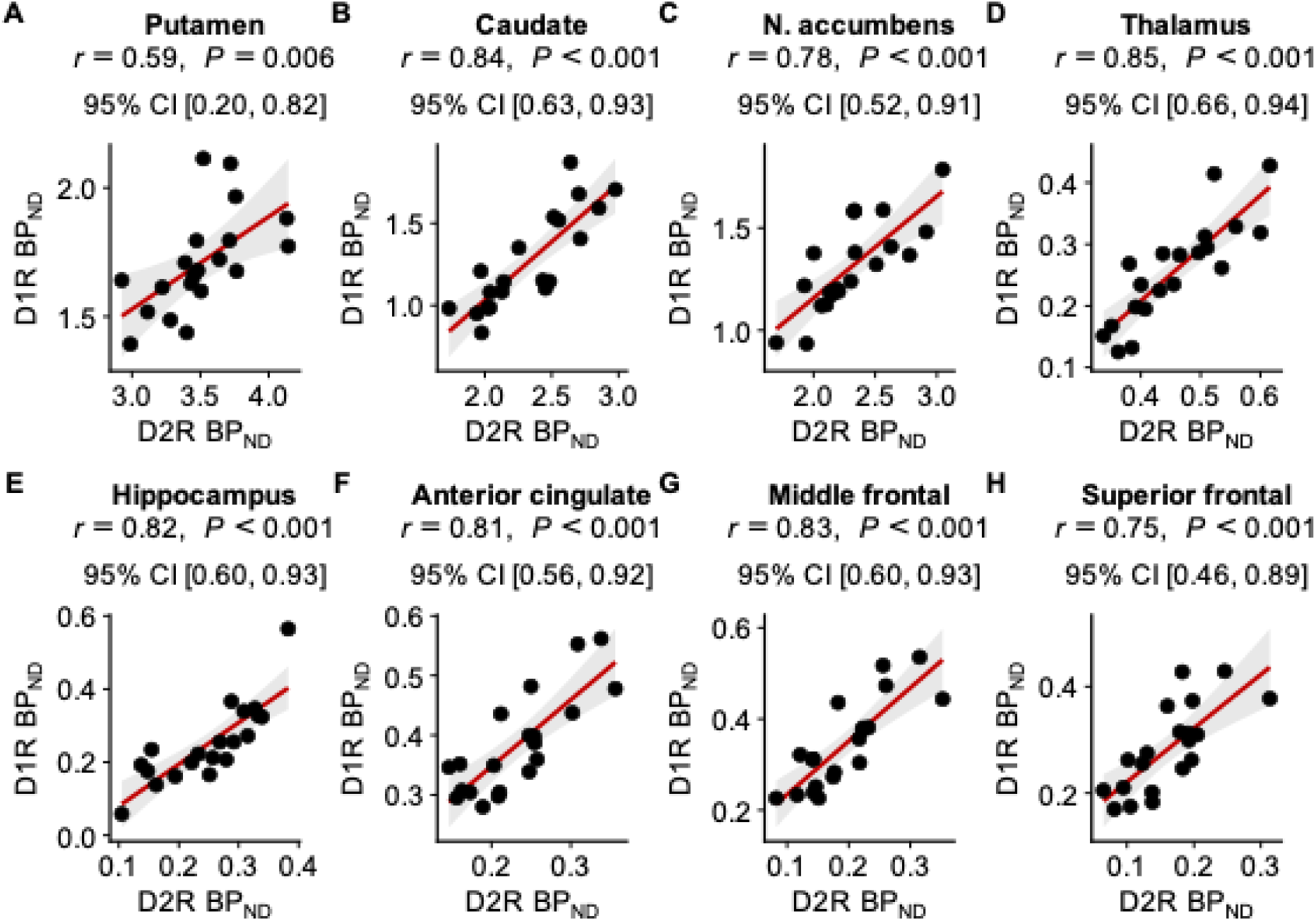
Within-subject correspondence between D1R and D2R availability. Regional D1R BP_ND_ measured with [¹¹C]SCH23390 and D2R BP_ND_ measured with [¹¹C]raclopride in the same participants (n = 20). Each point represents one participant. Red lines show ordinary least-squares fits; gray bands denote 95% confidence intervals for the fitted mean. Values above each panel are Pearson correlations with 95% confidence intervals. Exact *P* values were: **(A)** putamen, *P* = 0.00603, **(B)** caudate, *P* = 3.73 × 10⁻⁶, **(C)** nucleus accumbens, *P* = 4.84 × 10⁻⁵, **(D)** thalamus, *P* = 1.79 × 10⁻⁶, **(E)** hippocampus, *P* = 7.69 × 10⁻⁶, **(F)** anterior cingulate, *P* = 1.84 × 10⁻⁵, **(G)** middle frontal, *P* = 7.28 × 10⁻⁶, and **(H)** superior frontal, *P* = 1.48 × 10⁻⁴.

### Striatal D1R and D2R associations with WM and EM

The striatum-restricted PLS analysis revealed one significant LV1 (permutation test, *P* =.005; COV = 67.9%; Fig. 2 and Supplementary Table 3; all other LVs were non-significant, *P* >.47). D1R brain scores correlated broadly with WM and EM task performance (*r* =.10 to .15), with a significant positive correlation with numerical WM. D2R showed a more selective pattern of correlations with EM task performance (*r* =.10 to .19), with the strongest correlation for numerical EM. This PLS pattern suggests that striatal D1R availability is related to both EM and WM processes, whereas striatal D2R contributions are more specific to EM processes. Peaks from the striatum-restricted PLS analysis (Fig. 2B) were located in the bilateral caudate nucleus (Supplementary Table 3), within the associative striatum that supports cognitive processes.^40,51,52^ A formal overlap analysis using the striatal seven-network model^42^ identified major overlap with striatal regions linked to the cortical frontoparietal network (Fig. 2C).

**Figure 2.**
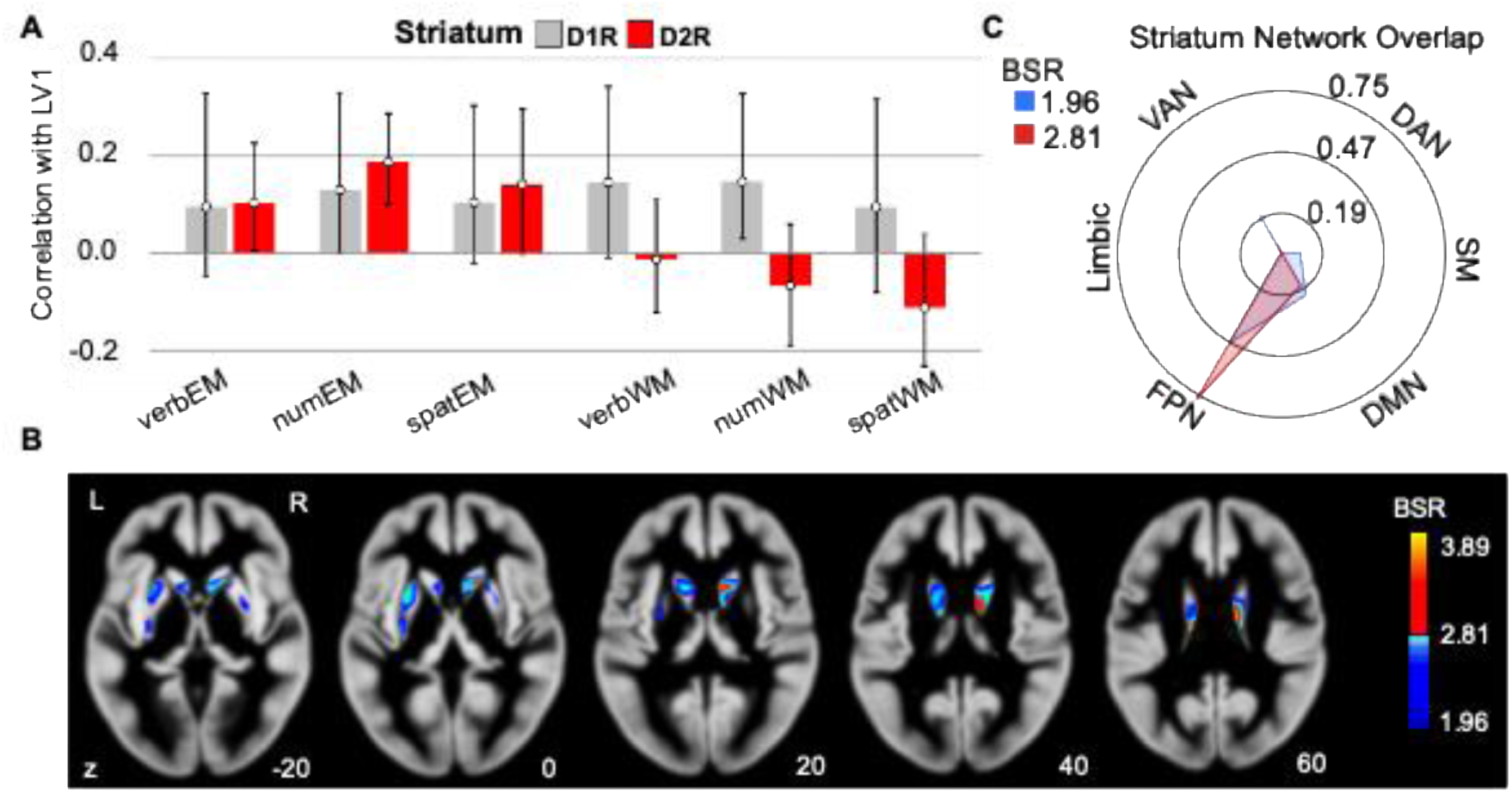
**Receptor–cognition associations and spatial pattern for the latent variable in the striatum-restricted analysis**. **(A)** Bootstrap-estimated correlations between each EM and WM task and the corresponding D1R or D2R brain scores for LV1 from the PLS analysis restricted to the striatum mask. Error bars represent 95% bootstrap confidence intervals. Gray bars = D1R, red bars = D2R. **(B)** Bootstrap ratio map for LV1. Warm colors indicate positive voxel saliences; cool colors indicate negative voxel saliences. Only voxels with |BSR| ≥ 3.28 are displayed. **(C)** Relative network overlap (cluster/network ratio) between thresholded LV1 saliences and canonical striatal connectivity networks.^46^ The radar plot shows the proportion of suprathreshold voxels within each network for positive (red) and negative (blue) saliences. EM = episodic memory; WM = working memory; BSR = bootstrap ratio; LV = latent variable; PLS = partial least squares.

### Extra-striatal D1R and D2R associations with WM and EM

**PFC**: The outcome from the PLS analysis restricted to PFC identified one significant latent variable (LV1; *P* =.012; COV = 41.1%; Fig. 3A & B; all other LVs non-significant *P* > 0.42). In LV1, higher D1R brain scores correlated consistently with WM (*r* = .19 to .22), whereas D2R correlated with EM (*r* = .12 to .20). Thus, LV1 captured a dissociation between DA receptor subtypes and cognitive domains within PFC. The overlap analysis revealed that the voxels contributing to the PFC spatial pattern were primarily located in the DMN and the FPN, (Fig. 3C, Supplementary Table 4).

**Figure 3.**
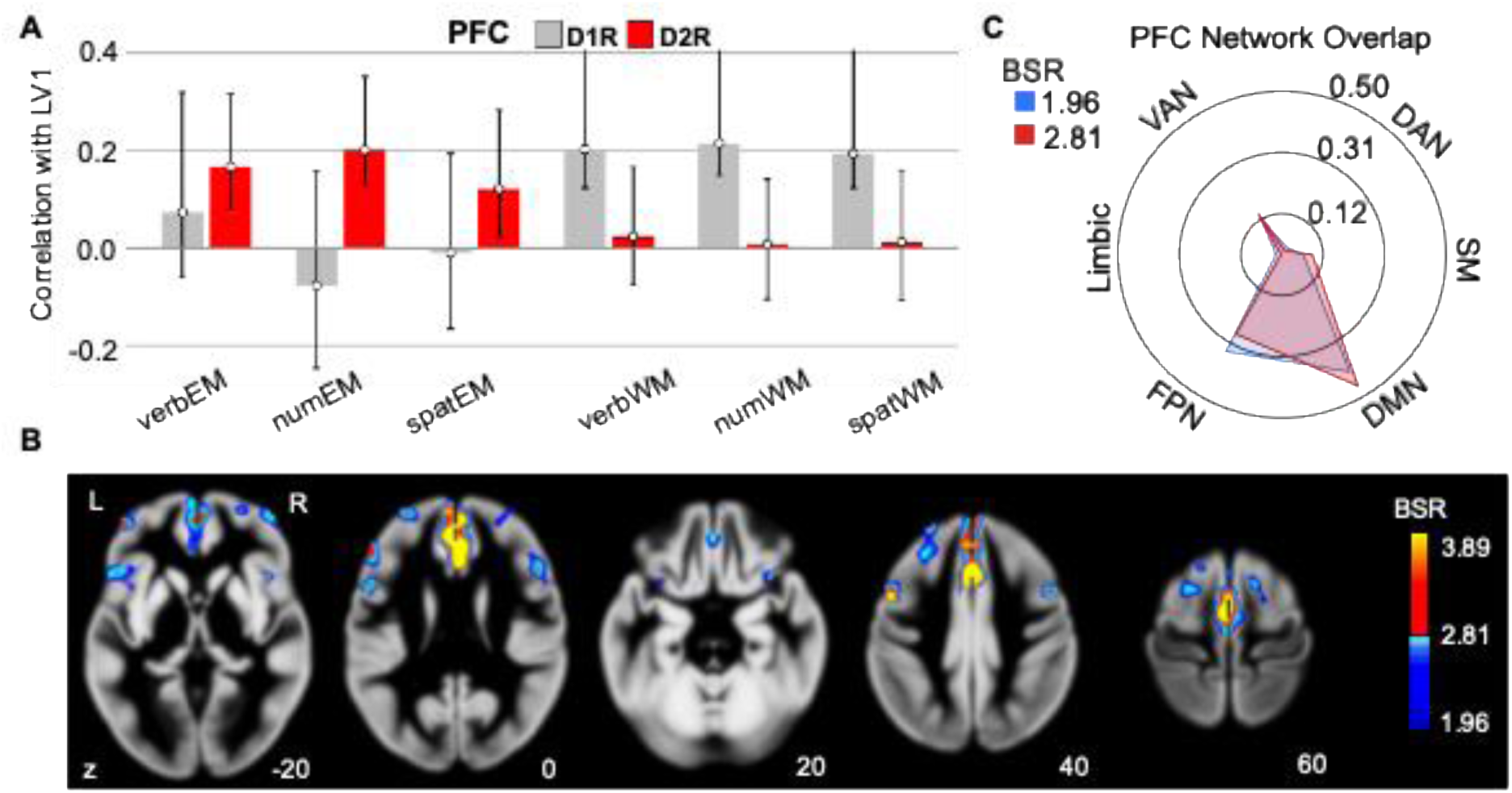
**Receptor–cognition associations and spatial pattern for the latent variable in the prefrontal cortex-restricted analysis**. **(A)** Bootstrap-estimated correlations between each EM and WM task and the corresponding D1R or D2R brain scores for LV1 from the PLS analysis restricted to the PFC mask. Error bars represent 95% bootstrap confidence intervals. Gray bars = D1R, red bars = D2R. **(B)** Bootstrap ratio map for LV1. Warm colors indicate positive voxel saliences; cool colors indicate negative voxel saliences. Only voxels with |BSR| ≥ 3.28 are displayed. **(C)** Relative network overlap (cluster/network ratio) between thresholded LV1 saliences and canonical cortical networks from the seven-network Yeo atlas.^45^ The radar plot shows the proportion of suprathreshold voxels within each network for positive (red) and negative (blue) saliences. EM = episodic memory; WM = working memory; BSR = bootstrap ratio; LV = latent variable; PLS = partial least squares; PFC = prefrontal cortex.

**MTL**: The PLS analysis restricted to the MTL revealed one significant LV according to the permutation test (*P* <.001; COV = 47.8%; Fig. 4A, Table S5; all other LVs were non-significant *P* > 0.31). The MTL pattern was dominated by sizable correlations of D2R with EM but not WM, and weak and non-significant correlations of D1R with WM and EM. Regionally, the spatial distribution suggested a broad D2R-EM pattern within the MTL, including hippocampus, entorhinal cortex, and parahippocampal cortex.

**Figure 4.**
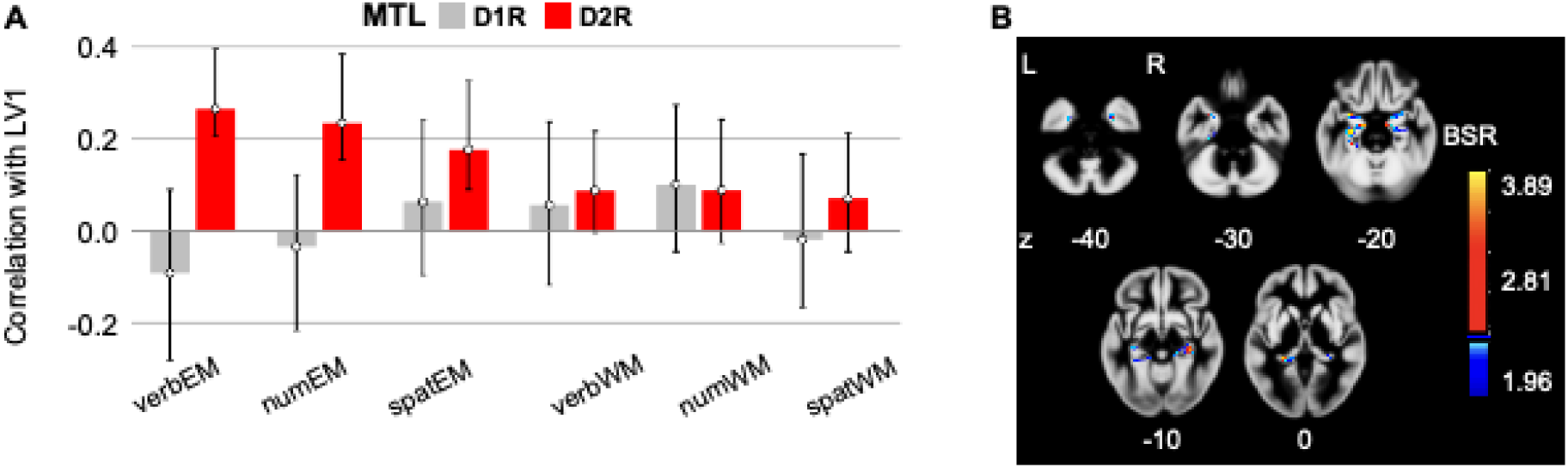
**Receptor–cognition associations and spatial pattern for the latent variable in the medial temporal lobe-restricted analysis**. **(A)** Bootstrap-estimated correlations between each EM and WM task and the corresponding D1R or D2R brain scores for LV1 from the PLS analysis restricted to the MTL mask. Error bars represent 95% bootstrap confidence intervals. Gray bars = D1R, red bars = D2R. **(B)** Bootstrap ratio map for LV1. Warm colors indicate positive voxel saliences; cool colors indicate negative voxel saliences. Only voxels with |BSR| ≥ 3.28 are displayed. EM = episodic memory; WM = working memory; BSR = bootstrap ratio; LV = latent variable; PLS = partial least squares; MTL = medial temporal lobe.

### Joint analysis of striatal-PFC-MTL D1R and D2R associations with WM and EM

The joint PLS analysis identified one significant latent variable (LV1; *P* =.011; COV = 41.9%; Fig. 5A and Supplementary Table 6; all other LVs were non-significant *P* > 0.39). LV1 captured a multivariate pattern linking DA receptor availability to cognitive performance within the PFC-Striatal-MTL network. Bootstrap maps showed that the receptor-cognition relationships captured by LV1 were primarily expressed in PFC and the striatum, and to a weaker degree in the MTL (Fig. 5B). Specifically, consistent with the region-specific analyses, LV1 was characterized by positive associations between D1R brain scores and WM performance (*r* =.18 to .21), whereas D2R brain scores correlated with EM (*r* =.16 to 0.24). Thus, the joint analysis highlighted the differential D1R and D2R associations with EM and WM performance.

**Figure 5.**
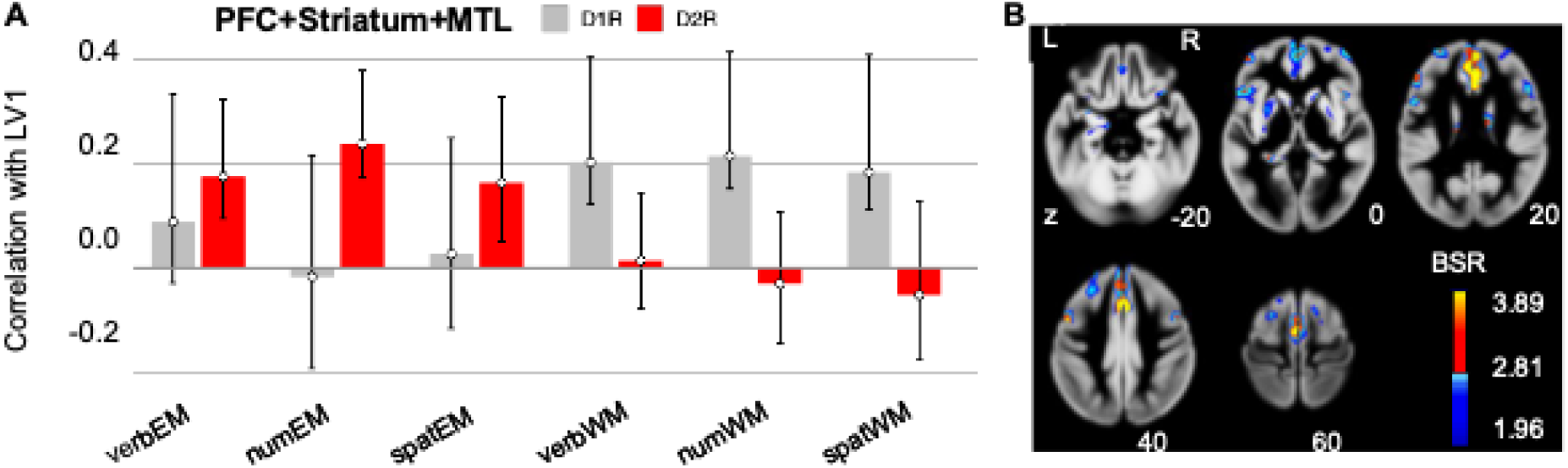
**Receptor–cognition associations and spatial pattern for the latent variable in the joint analysis of prefrontal cortex, striatum, and medial temporal lobe**. **(A)** Bootstrap-estimated correlations between each EM and WM task and the corresponding D1R or D2R brain scores for LV1 from the joint PLS analysis across PFC, striatum, and MTL. Error bars represent 95% bootstrap confidence intervals. Gray bars = D1R, red bars = D2R. **(B)** Bootstrap ratio map for LV1. Warm colors indicate positive voxel saliences; cool colors indicate negative voxel saliences. Only voxels with |BSR| ≥ 3.28 are displayed. **(C)** Regional contribution to the thresholded LV1 pattern, expressed as the proportion of suprathreshold voxels within each anatomical mask for positive (red) and negative (blue) saliences. EM = episodic memory; WM = working memory; BSR = bootstrap ratio; LV = latent variable; PLS = partial least squares; PFC = prefrontal cortex; MTL = medial temporal lobe.

## Discussion

We analyzed two exceptionally large PET cohorts to test whether D1R and D2R availability show partly dissociable associations with WM and EM. Striatal D1R availability showed relatively broad associations with memory performance, whereas striatal D2R availability was weighted toward EM. In PFC, the pattern more clearly differentiated D1R–WM from D2R–EM associations, and the MTL pattern was dominated by D2R–EM. The joint analysis showed that preferential D1R–WM and D2R–EM associations were embedded within a distributed striatal–prefrontal–medial temporal architecture. Thus, receptor specialization was not uniform across the brain but varied across the neural systems in which the receptors were expressed.

WM depends on interactions between striatal regions, notably the caudate nucleus, and cortical regions, notably frontoparietal cortex.^4,5,26,53^ The observed associations of caudate and PFC D1R availability with WM therefore support a role of D1R signaling within corticostriatal networks. Specifically, the D1R–WM association accords with theoretical and experimental accounts in which D1R signaling stabilizes task-relevant representations.^3,5–7,9,54^ D1R activation has been linked to persistent activity and robust attractor states that protect WM representations against interference, and pharmacological work in humans indicates that D1R agonism can improve delayed match-to-sample performance,^8^ although D1R effects on cognition are thought to follow an inverted-U dose–response function.^7^ Related evidence links lower D1R availability to reduced functional-network segregation at rest^27^ and to reduced caudate functional differentiation during WM in aging.^46^ Together, these observations suggest that individual differences in D1R availability may contribute to the stability and specificity of neural representations required for successful WM.

We did not observe reliable D2R–WM associations in any of the PLS models. A role of D2R was expected from previous findings that D2R signaling is linked to WM updating.^3,5,9,11^ One possibility is that D2R availability measured at rest, as in the present study, is less sensitive to individual differences in WM updating than dynamic D2R engagement. For instance, WM updating training was found to alter striatal DA release and [¹¹C]raclopride displacement during task performance^55^ but did not influence striatal D2R availability at rest.^56^ Thus, our findings do not rule out a contribution of D2R to WM updating, but it may be expressed primarily through phasic DA dynamics rather than stable receptor levels.

EM performance was related to D2R availability in striatum and PFC and most strongly in hippocampus/MTL, whereas D2R availability was not reliably associated with WM. This selectivity raises the possibility that D2R is particularly relevant to plasticity processes involved in forming new memory traces. Whereas WM can rely on temporary activation of existing representations, EM requires the formation, consolidation, and later reactivation of new traces. The EM tasks used here required encoding and retrieval after relatively short delays. At this timescale, individual differences in EM may depend particularly strongly on D2R-related plasticity.^16,20^ D1R signaling may instead be especially important for late-phase LTP, novelty-related consolidation, and longer-term stabilization of memory traces.^13,14,18,19^ In genetically modified mice, D2R deletion reduced activity-dependent plasticity at the CA3–CA1 synapse and impaired hippocampus-dependent memory.^57^ The prominent hippocampal D2R–EM association observed here extends this mechanistic evidence by showing that individual differences in resting D2R availability within the human MTL are selectively related to EM.

Viewed together, these regional findings point to a broader network architecture for receptor–memory associations. In PFC, reliable saliences were concentrated in FPN and DMN territories, whereas the striatal pattern primarily overlapped FPN-linked territories and the MTL pattern extended across hippocampal, entorhinal, and parahippocampal regions (Figs. 2C, 3C and 4B, Supplementary Tables 3-6). This distribution suggests that receptor–cognition associations are embedded within interacting control and mnemonic systems rather than confined to isolated anatomical regions.^43,44^ Because spatial overlap does not establish functional coupling, future multimodal studies combining receptor PET with task-based or resting-state fMRI could test whether D1R availability preferentially predicts corticostriatal and FPN engagement during WM, whereas D2R availability predicts interactions among MTL, DMN and striatum during EM.^26,27,29^ Within-subject dual-tracer studies could further determine whether relative D1R and D2R availability predicts network engagement across cognitive states ^58^. Such work would extend the present spatial-overlap findings towards a mechanistic account of receptor-specific network dynamics.

Several limitations should be noted. First, D1R and D2R availability were measured with different radioligands in separate cohorts, precluding direct within-subject comparison of receptor-cognition associations. The studies were nevertheless closely harmonized. Participants were recruited through the population registry in the same city, and imaging was performed using the same PET and MRI systems. Mean age and sex distribution were also comparable, although the D1R cohort reported approximately one additional year of education. Importantly, identical cognitive tasks were administered, with no significant between-cohort differences in task performance. Second, extrastriatal [¹¹C]raclopride quantification warrants caution because D2R density and signal-to-noise ratio are substantially lower outside the striatum.^34^ The D2R cohort comprised 180 participants, an unusually large sample for a molecular PET study, providing greater statistical precision for detecting systematic between-person covariance. Moreover, the distributed PLS patterns were evaluated using permutation testing and bootstrap resampling rather than inferred from isolated regional associations. Previous work has shown that the regional distribution of [¹¹C]raclopride BP_ND_ corresponds to postmortem and [¹⁸F]fallypride D2R distributions,^37^ while test-retest studies have reported high reliability.^35,36^ In the 20 participants assessed with both tracers, D1R-D2R correspondence was moderate to strong in both striatal and extrastriatal regions and importantly was not systematically weaker extrastriatally (Fig. 1). Together with the large sample and bootstrap-supported spatial patterns, they indicate that the extrastriatal estimates retained systematic between-person information and that the observed receptor-cognition patterns are unlikely to reflect random measurement noise alone. Finally, [¹¹C]SCH23390 is not entirely selective for D1R, and approximately one quarter of the cortical signal may reflect 5-HT2A receptor binding.^59^ Cortical receptor–cognition associations should therefore be interpreted with these tracer limitations in mind.

Taken together, our findings provide a receptor-specific account of how distributed dopaminergic architecture, comprising distinct yet complementary D1R and D2R systems, differentially supports working and episodic memory. An important question for future research is *why* higher receptor availability is beneficial for memory. One possibility is that it provides more receptor targets for task-evoked DA release without necessarily implying higher DA tone at rest.^22,60^ Higher receptor availability may therefore be beneficial when paired with appropriate DA release dynamics but detrimental when combined with excessive DA tone or receptor stimulation.^7^ Future task or hybrid PET designs could test this account by jointly estimating receptor availability and task-evoked DA dynamics within the same individuals.

## Data and Code Availability

Swedish data-protection laws prohibit us from providing the data in the public domain, but data can be requested from the authors and subsequently transferred for well-defined projects that are in line with the original ethical approvals. Code used for the analyses are provided at the OSF repository: https://osf.io/29yk7

## Acknowledgments and funding sources

This work was supported by the Swedish Research Council (grant numbers 421-2012-648; 2017-02217; 2022-01804); Umeå University; Umeå University–Karolinska Institute Strategic Neuroscience Program; the Knut and Alice Wallenberg Foundation (grant number 2015.0277); the Torsten and Ragnar Söderberg Foundation; an Alexander von Humboldt Research award; a donation from the Jochnick Foundation; Swedish Brain Power; Alzheimerfonden (grant number: AF-967710); Riksbankens Jubileumsfond (grant number: P20-0779); Västerbotten County Council; Innovation Fund of the Max Planck Society; and Gottfried Wilhelm Leibniz Research Award 2010 of the German Research Foundation (DFG). The DYNAMIC project was funded by the Swedish Research Council (grant number 2021-02558); Knut and Alice Wallenberg Foundation; Bank of Sweden (RJ, grant number P20-0515); StratNeuro grant at Karolinska Institute.

## References

1. Carlsson A, Lindqvist M, Magnusson T, Waldeck B. On the Presence of 3-Hydroxytyramine in Brain. Science (1979). 1958;127(3296):471–471. doi:10.1126/science.127.3296.471.a

2. Cools R, D’Esposito M. Inverted-U-shaped dopamine actions on human working memory and cognitive control. Biol Psychiatry. 2011;69(12):e113–25. doi:10.1016/j.biopsych.2011.03.028

3. Keeler JF, Pretsell DO, Robbins TW. Functional implications of dopamine D1 vs. D2 receptors: A “prepare and select” model of the striatal direct vs. indirect pathways. Neuroscience. 2014;282:156–175. doi:10.1016/j.neuroscience.2014.07.021

4. Eriksson J, Vogel EK, Lansner A, Bergström F, Nyberg L. Neurocognitive Architecture of Working Memory. Neuron. 2015;88(1):33–46. doi:10.1016/j.neuron.2015.09.020

5. O’Reilly RC. Biologically based computational models of high-level cognition. Science. 2006;314(5796):91–94. doi:10.1126/science.1127242

6. Durstewitz D, Seamans JK. The dual-state theory of prefrontal cortex dopamine function with relevance to catechol-o-methyltransferase genotypes and schizophrenia. Biol Psychiatry. 2008;64(9):739–749. doi:10.1016/j.biopsych.2008.05.015

7. Vijayraghavan S, Wang M, Birnbaum SG, Williams G V., Arnsten AFT. Inverted-U dopamine D1 receptor actions on prefrontal neurons engaged in working memory. Nat Neurosci. 2007;10(3):376–384. doi:10.1038/nn1846

8. Müller U, von Cramon DY, Pollmann S. D1- versus D2-receptor modulation of visuospatial working memory in humans. J Neurosci. 1998;18(7):2720–2728. http://www.ncbi.nlm.nih.gov/pubmed/9502829

9. Frank MJ, O’Reilly RC. A mechanistic account of striatal dopamine function in human cognition: psychopharmacological studies with cabergoline and haloperidol. Behavioral neuroscience. 2006;120(3):497–517. doi:10.1037/0735-7044.120.3.497

10. Grill F, Guitart-Masip M, Johansson J, et al. Dopamine release in human associative striatum during reversal learning. Nature Communications 2024 15:1. 2024;15(1):1-9. doi:10.1038/s41467-023-44358-w

11. Van Holstein M, Aarts E, Van Der Schaaf ME, et al. Human cognitive flexibility depends on dopamine D2 receptor signaling. Psychopharmacology (Berl). 2011;218(3):567–578. doi:10.1007/s00213-011-2340-2

12. Tulving E, Thomson DM. Encoding specificity and retrieval processes in episodic memory. Psychol Rev. 1973;80(5):352–373. doi:10.1037/h0020071

13. Lisman J, Grace AA, Duzel E. A neoHebbian framework for episodic memory; role of dopamine-dependent late LTP. Trends Neurosci. 2011;34(10):536–547. doi:10.1016/j.tins.2011.07.006

14. Lisman JE, Grace AA. The Hippocampal-VTA Loop: Controlling the Entry of Information into Long-Term Memory. Neuron. 2005;46(5):703–713. doi:10.1016/j.neuron.2005.05.002

15. Bethus I, Tse D, Morris RGM. Dopamine and memory: Modulation of the persistence of memory for novel hippocampal NMDA receptor-dependent paired associates. Journal of Neuroscience. 2010;30(5):1610–1618. doi:10.1523/JNEUROSCI.2721-09.2010

16. Hagena H, Manahan-Vaughan D. Interplay of hippocampal long-term potentiation and long-term depression in enabling memory representations. Philosophical Transactions of the Royal Society B: Biological Sciences. 2024;379(1906). doi:10.1098/rstb.2023.0229

17. Nabavi S, Fox R, Proulx CD, Lin JY, Tsien RY, Malinow R. Engineering a memory with LTD and LTP. Nature. 2014;511(7509):348–352. doi:10.1038/nature13294

18. Jay TM. Dopamine: a potential substrate for synaptic plasticity and memory mechanisms. Prog Neurobiol. 2003;69(6):375–390. doi:10.1016/S0301-0082(03)00085-6

19. Lemon N, Manahan-Vaughan D. Dopamine D _1_ /D _5_ Receptors Gate the Acquisition of Novel Information through Hippocampal Long-Term Potentiation and Long-Term Depression. The Journal of Neuroscience. 2006;26(29):7723–7729. doi:10.1523/JNEUROSCI.1454-06.2006

20. Rocchetti J, Isingrini E, Dal Bo G, et al. Presynaptic D2 dopamine receptors control long-term depression expression and memory processes in the temporal hippocampus. Biol Psychiatry. 2015;77(6):513–525. doi:10.1016/j.biopsych.2014.03.013

21. Takahashi H, Kato M, Hayashi M, et al. Memory and frontal lobe functions; possible relations with dopamine D2 receptors in the hippocampus. Neuroimage. 2007;34(4):1643–1649. doi:10.1016/j.neuroimage.2006.11.008

22. Karalija N, Papenberg G, Wåhlin A, et al. C957T-mediated Variation in Ligand Affinity Affects the Association between 11 C-raclopride Binding Potential and Cognition. J Cogn Neurosci. 2019;31(2):314–325. doi:10.1162/jocn_a_01354

23. Takahashi H, Kato M, Takano H, et al. Differential contributions of prefrontal and hippocampal dopamine D 1 and D2 receptors in human cognitive functions. Journal of Neuroscience. 2008;28(46):12032–12038. doi:10.1523/JNEUROSCI.3446-08.2008

24. Papenberg G, Karalija N, Salami A, et al. Balance between Transmitter Availability and Dopamine D2 Receptors in Prefrontal Cortex Influences Memory Functioning. Cerebral Cortex. 2020;30(3):989–1000. doi:10.1093/cercor/bhz142

25. Papenberg G, Karalija N, Salami A, et al. Aging-related losses in dopamine D2/3 receptor availability are linked to working-memory decline across five years. Cerebral Cortex. 2025;35(2). doi:10.1093/cercor/bhae481

26. Rieckmann A, Karlsson S, Fischer H, Bäckman L. Caudate dopamine D1 receptor density is associated with individual differences in frontoparietal connectivity during working memory. J Neurosci. 2011;31(40):14284–14290. doi:10.1523/JNEUROSCI.3114-11.2011

27. Pedersen R, Johansson J, Salami A. Dopamine D1-signaling modulates maintenance of functional network segregation in aging. Aging Brain. 2023;3. doi:10.1016/j.nbas.2023.100079

28. Johansson J, Nordin K, Pedersen R, et al. Biphasic patterns of age-related differences in dopamine D1 receptors across the adult lifespan. Cell Rep. 2023;42(9). doi:10.1016/j.celrep.2023.113107

29. Nyberg L, Karalija N, Salami A, et al. Dopamine D2 receptor availability is linked to hippocampal–caudate functional connectivity and episodic memory. Proceedings of the National Academy of Sciences. 2016;113(28):7918–7923. doi:10.1073/pnas.1606309113

30. Nordin K, Gorbach T, Pedersen R, et al. DyNAMiC: A prospective longitudinal study of dopamine and brain connectomes: A new window into cognitive aging. J Neurosci Res. 2022;100(6):1296–1320. doi:10.1002/jnr.25039

31. Nevalainen N, Riklund K, Andersson M, et al. COBRA: A prospective multimodal imaging study of dopamine, brain structure and function, and cognition. Brain Res. 2015;1612:83–103. doi:10.1016/j.brainres.2014.09.010

32. Hall H, Sedvall G, Magnusson O, Kopp J, Halldin C, Farde L. Distribution of D1-and D2-dopamine receptors, and dopamine and its metabolites in the human brain. Neuropsychopharmacology. 1994;11(4):245–256. doi:10.1038/sj.npp.1380111

33. Freiburghaus T, Svensson JE, Matheson GJ, et al. Low convergent validity of [11C]raclopride binding in extrastriatal brain regions: A PET study of within-subject correlations with [11C]FLB 457. Neuroimage. 2021;226. doi:10.1016/j.neuroimage.2020.117523

34. Svensson JE, Schain M, Plavén-Sigray P, et al. Validity and reliability of extrastriatal [11C]raclopride binding quantification in the living human brain. Neuroimage. 2019;202. doi:10.1016/j.neuroimage.2019.116143

35. Alakurtti K, Johansson JJ, Joutsa J, et al. Long-term test–retest reliability of striatal and extrastriatal dopamine D2/3 receptor binding: study with [11C]raclopride and high-resolution PET. Journal of Cerebral Blood Flow & Metabolism. 2015;35(7):1199–1205. doi:10.1038/jcbfm.2015.53

36. Karalija N, Jonassson L, Johansson J, et al. High long-term test–retest reliability for extrastriatal 11 C-raclopride binding in healthy older adults. Journal of Cerebral Blood Flow & Metabolism. 2020;40(9):1859–1868. doi:10.1177/0271678X19874770

37. Papenberg G, Jonasson L, Karalija N, et al. Mapping the landscape of human dopamine D2/3 receptors with [11C]raclopride. Brain Struct Funct. 2019;224(8):2871–2882. doi:10.1007/s00429-019-01938-1

38. McIntosh AR, Lobaugh NJ. Partial least squares analysis of neuroimaging data: applications and advances. Neuroimage. 2004;23(SUPPL. 1):S250–S263. doi:10.1016/j.neuroimage.2004.07.020

39. Postuma RB, Dagher A. Basal ganglia functional connectivity based on a meta-analysis of 126 positron emission tomography and functional magnetic resonance imaging publications. Cereb Cortex. 2006;16(10):1508–1521. doi:10.1093/cercor/bhj088

40. Alexander GE, DeLong MR, Strick PL. Parallel Organization of Functionally Segregated Circuits Linking Basal Ganglia and Cortex. Annu Rev Neurosci. 1986;9(1):357–381. doi:10.1146/annurev.ne.09.030186.002041

41. Thomas Yeo BT, Krienen FM, Sepulcre J, et al. The organization of the human cerebral cortex estimated by intrinsic functional connectivity. J Neurophysiol. 2011;106(3):1125–1165. doi:10.1152/jn.00338.2011

42. Choi EY, Thomas Yeo BT, Buckner RL. The organization of the human striatum estimated by intrinsic functional connectivity. J Neurophysiol. 2012;108(8):2242–2263. doi:10.1152/jn.00270.2012

43. Dixon ML, De La Vega A, Mills C, et al. Heterogeneity within the frontoparietal control network and its relationship to the default and dorsal attention networks. Proc Natl Acad Sci U S A. 2018;115(7):E1598–E1607. doi:10.1073/pnas.1715766115

44. Buckner RL, DiNicola LM. The brain’s default network: updated anatomy, physiology and evolving insights. Nat Rev Neurosci. 2019;20(10):593–608. doi:10.1038/s41583-019-0212-7

45. Margulies DS, Ghosh SS, Goulas A, et al. Situating the default-mode network along a principal gradient of macroscale cortical organization. Proc Natl Acad Sci U S A. 2016;113(44):12574–12579. doi:10.1073/pnas.1608282113

46. Korkki SM, Johansson J, Nordin K, et al. Dedifferentiation of caudate functional organization is linked to reduced D1 dopamine receptor availability and poorer memory function in aging. Imaging Neuroscience. 2025;3. doi:10.1162/imag_a_00462

47. Ichise M, Toyama H, Innis RB, Carson RE. Strategies to improve neuroreceptor parameter estimation by linear regression analysis. Journal of Cerebral Blood Flow and Metabolism. 2002;22(10):1271–1281. doi:10.1097/01.WCB.0000038000.34930.4E

48. Hoffmann M, Billot B, Greve DN, Iglesias JE, Fischl B, Dalca A V. SynthMorph: Learning contrast-invariant registration without acquired images. IEEE Trans Med Imaging. 2022;41(3):543–558. doi:10.1109/TMI.2021.3116879

49. Desikan RS, Ségonne F, Fischl B, et al. An automated labeling system for subdividing the human cerebral cortex on MRI scans into gyral based regions of interest. Neuroimage. 2006;31(3):968–980. doi:10.1016/j.neuroimage.2006.01.021

50. Haber SN, Fudge JL, McFarland NR. Striatonigrostriatal pathways in primates form an ascending spiral from the shell to the dorsolateral striatum. J Neurosci. 2000;20(6):2369–2382. http://www.ncbi.nlm.nih.gov/pubmed/10704511

51. Haber SN, Fudge JL, McFarland NR. Striatonigrostriatal pathways in primates form an ascending spiral from the shell to the dorsolateral striatum. J Neurosci. 2000;20(6):2369–2382. http://www.ncbi.nlm.nih.gov/pubmed/10704511

52. Tziortzi AC, Haber SN, Searle GE, et al. Connectivity-based functional analysis of dopamine release in the striatum using diffusion-weighted MRI and positron emission tomography. Cerebral Cortex. 2014;24(5):1165–1177. doi:10.1093/cercor/bhs397

53. Chatham CH, Frank MJ, Badre D. Corticostriatal output gating during selection from working memory. Neuron. 2014;81(4):930–942. doi:10.1016/j.neuron.2014.01.002

54. Arnsten AFT, Cai JX, Murphy BL, Goldman-Rakic PS. Psychopharmacology Dopamine D1 Receptor Mechanisms in the Cognitive Performance of Young Adult and Aged Monkeys. Vol 116. 1994.

55. Bäckman L, Nyberg L, Soveri A, et al. Effects of working-memory training on striatal dopamine release. Science. 2011;333(6043):718. doi:10.1126/science.1204978

56. McNab F, Varrone A, Farde L, et al. Changes in cortical dopamine D1 receptor binding associated with cognitive training. Science. 2009;323(5915):800–802. doi:10.1126/science.1166102

57. Espadas I, Ortiz O, Garcia-Sanz P, et al. Dopamine D2R is Required for Hippocampal-dependent Memory and Plasticity at the CA3-CA1 Synapse. Cerebral Cortex. 2021;31(4):2187–2204. doi:10.1093/cercor/bhaa354

58. Manza P, Tomasi D, Demiral ŞB, et al. Neural basis for individual differences in the attention-enhancing effects of methylphenidate. Proc Natl Acad Sci U S A. 2025;122(13). doi:10.1073/pnas.2423785122

59. Ekelund J, Slifstein M, Narendran R, et al. In vivo DA D1 receptor selectivity of NNC 112 and SCH 23390. Mol Imaging Biol. 2007;9(3):117–125. doi:10.1007/s11307-007-0077-4

60. Lövdén M, Karalija N, Andersson M, et al. Latent-Profile Analysis Reveals Behavioral and Brain Correlates of Dopamine-Cognition Associations. Cerebral Cortex. 2018;28(11):3894–3907. doi:10.1093/cercor/bhx253

