## Supplemental material for "Differential associations of human dopamine D1 and D2 receptors with working memory and episodic long-term memory"

Lars Stiernman
Email: lars.stiernman@umu.se


**This PDF file includes:**

Supplementary Fig. 1
Supplementary Table 1-6

**Supplementary Figure 1.** Distribution of raw episodic and working memory scores across cohorts.

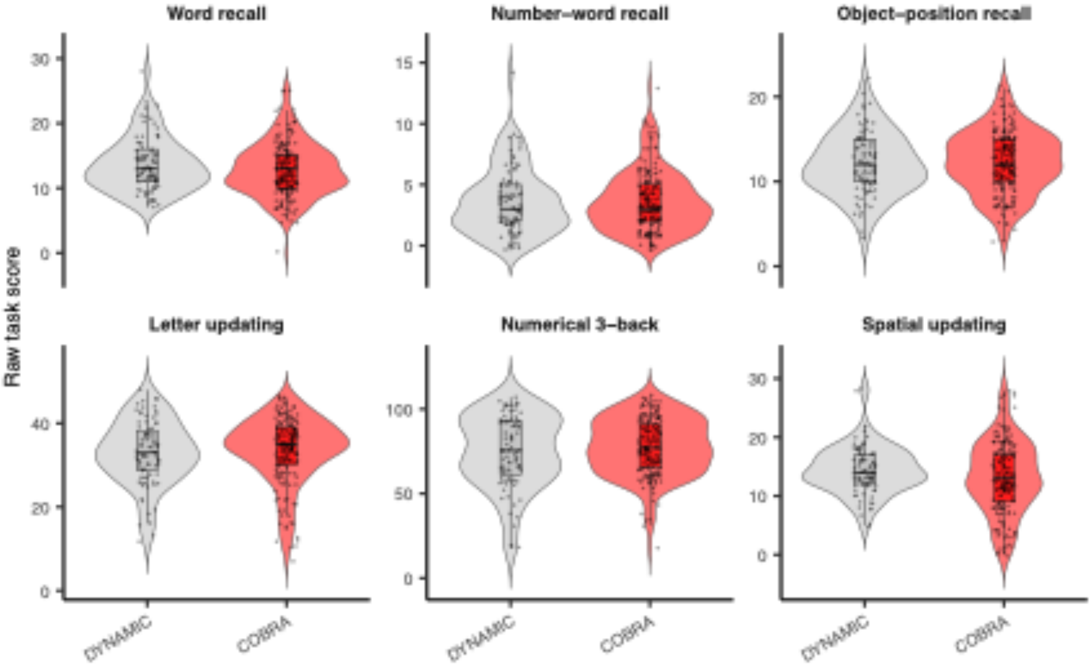


Violin plots show raw task-score distributions for the three episodic memory tasks (Word recall, Number–word recall, Object–position recall) and the three working memory tasks (Letter updating, Numerical 3-back, Spatial updating) in the DYNAMIC (D1R) and COBRA (D2R) cohorts. The width of each violin represents the kernel density estimate of scores at each value, with wider sections indicating a higher relative concentration of participants in that score range. Overlaid boxplots show the median and interquartile range. Jittered points represent individual participants. Scores are shown on their original task-specific scales, with separate y-axis ranges for each task.

**Supplementary Table 1.** Cognitive task characteristics by cohort.

| Domain | Modality | Cohort | n | Mean | SD | Skewness | Floor (%) | Ceiling (%) | Welch t | Welch df | *P* | *pFDR* | α |
|---|---|---|---|---|---|---|---|---|---|---|---|---|---|
| EM | Verbal | D1R | 84 | 13.63 | 4.16 | 0.85 | 0.0 | 0.0 | 1.45 | 162.4 | 0.149 | 0.447 | 0.70 |
| EM | Verbal | D2R | 179 | 12.83 | 4.16 | 0.35 | 0.6 | 0.0 | 1.45 | 162.4 | 0.149 | 0.447 | 0.68 |
| EM | Numerical | D1R | 84 | 3.61 | 2.71 | 1.00 | 9.5 | 0.0 | 0.05 | 148.1 | 0.958 | 0.958 | 0.70 |
| EM | Numerical | D2R | 180 | 3.59 | 2.44 | 0.92 | 5.6 | 0.0 | 0.05 | 148.1 | 0.958 | 0.958 | 0.68 |
| EM | Spatial | D1R | 84 | 12.08 | 3.73 | 0.17 | 0.0 | 0.0 | -0.35 | 160.3 | 0.726 | 0.872 | 0.70 |
| EM | Spatial | D2R | 180 | 12.26 | 3.69 | -0.08 | 0.0 | 0.0 | -0.35 | 160.3 | 0.726 | 0.872 | 0.68 |
| WM | Verbal | D1R | 84 | 32.92 | 7.76 | -0.44 | 0.0 | 1.2 | -0.48 | 165.9 | 0.629 | 0.872 | 0.68 |
| WM | Verbal | D2R | 180 | 33.42 | 7.96 | -1.03 | 0.0 | 0.0 | -0.48 | 165.9 | 0.629 | 0.872 | 0.59 |
| WM | Numerical | D1R | 84 | 74.62 | 21.55 | -0.59 | 0.0 | 0.0 | -1.09 | 132.5 | 0.278 | 0.555 | 0.68 |
| WM | Numerical | D2R | 180 | 77.53 | 16.91 | -0.44 | 0.0 | 0.6 | -1.09 | 132.5 | 0.278 | 0.555 | 0.59 |
| WM | Spatial | D1R | 84 | 14.38 | 4.12 | 0.53 | 0.0 | 0.0 | 1.96 | 230.4 | 0.052 | 0.310 | 0.68 |
| WM | Spatial | D2R | 180 | 13.12 | 6.17 | -0.04 | 2.2 | 0.0 | 1.96 | 230.4 | 0.052 | 0.310 | 0.59 |

Descriptive statistics, skewness, and floor/ceiling effects were calculated from raw task scores. Floor and ceiling effects indicate the percentage of participants scoring at the minimum or maximum possible score for each task. Welch tests compare DYNAMIC (D1R) and COBRA (D2R) for each task; both nominal p-values and FDR-corrected p-values across the six tasks are reported. Cronbach's alpha (α) refers to the corresponding episodic-memory or working-memory construct within each cohort, computed from standardized task scores.

**Supplementary Table 2.** Intercorrelations (Pearson correlations) within each cohort.

***DYNAMIC/D1R***

| Task | EM Verbal | EM Numerical | EM Spatial | WM Verbal | WM Numerical | WM Spatial |
|---|---|---|---|---|---|---|
| EM Verbal | 1.00 | 0.43 | 0.53 | 0.39 | 0.37 | 0.46 |
| EM Numerical | 0.43 | 1.00 | 0.37 | 0.20 | 0.13 | 0.14 |
| EM Spatial | 0.53 | 0.37 | 1.00 | 0.27 | 0.31 | 0.24 |
| WM Verbal | 0.39 | 0.20 | 0.27 | 1.00 | 0.44 | 0.35 |
| WM Numerical | 0.37 | 0.13 | 0.31 | 0.44 | 1.00 | 0.44 |
| WM Spatial | 0.46 | 0.14 | 0.24 | 0.35 | 0.44 | 1.00 |

***COBRA/D2R***

| Task | EM Verbal | EM Numerical | EM Spatial | WM Verbal | WM Numerical | WM Spatial |
|---|---|---|---|---|---|---|
| EM Verbal | 1.00 | 0.47 | 0.37 | 0.25 | 0.29 | 0.23 |
| EM Numerical | 0.47 | 1.00 | 0.40 | 0.28 | 0.19 | 0.14 |
| EM Spatial | 0.37 | 0.40 | 1.00 | 0.10 | 0.34 | 0.11 |
| WM Verbal | 0.25 | 0.28 | 0.10 | 1.00 | 0.38 | 0.23 |
| WM Numerical | 0.29 | 0.19 | 0.34 | 0.38 | 1.00 | 0.37 |
| WM Spatial | 0.23 | 0.14 | 0.11 | 0.23 | 0.37 | 1.00 |

**Supplementary Table 3.** Region-specific PLS analysis of striatum.

| Region | Hemi | k | BSR | X | Y | Z | Network |
|---|---|---|---|---|---|---|---|
| Caudate | R | 1335 | 3.83 | 12 | -4 | 18 | FPN |
| Caudate | L | 188 | 3.95 | -15 | -13 | 19 | FPN |

Region defined from the Neuromorphometric atlas and coordinates are in MNI space. $k$ = cluster size, BSR = Bootstrap ratio, DMN = Default mode network, FPN = Frontoparietal network.

**Supplementary Table 4**. Region-specific PLS analysis of PFC.

| Region | Hemi | k | BSR | X | Y | Z | Network |
|---|---|---|---|---|---|---|---|
| posterior orbital gyrus | R | 115 | 3.52 | 39 | 19 | -18 | DMN |
| superior frontal gyrus medial segment | L | 2329<br>2 | 5.38 | -4 | 40 | 28 | DMN |
| middle frontal gyrus | R | 334 | 3.86 | 47 | 56 | -4 | FPN |
| middle frontal gyrus | L | 303 | 3.60 | -46 | 53 | -4 | FPN |
| triangular part of the inferior frontal gyrus | L | 266 | 3.40 | -50 | 21 | -4 | DMN |
| anterior insula | R | 103 | 3.69 | 44 | 17 | -5 | VAN |
| middle frontal gyrus | R | 258 | 3.21 | 29 | 58 | 4 | FPN |
| middle frontal gyrus | L | 511 | 3.44 | -44 | 43 | 12 | FPN |
| precentral gyrus | L | 1866 | 4.53 | -48 | 5 | 38 | DAN |
| middle frontal gyrus | L | 132 | 3.22 | -29 | 58 | 19 | FPN |
| middle frontal gyrus | R | 1162 | 3.87 | 42 | 19 | 28 | FPN |
| superior frontal gyrus | L | 275 | 4.05 | -24 | 48 | 36 | DMN |
| middle frontal gyrus | R | 210 | 3.27 | 48 | 10 | 40 | FPN |
| middle frontal gyrus | L | 251 | 3.22 | -27 | 38 | 45 | FPN |
| superior frontal gyrus | L | 221 | 3.58 | -26 | 10 | 65 | FPN |

Region defined from the Neuromorphometric atlas and coordinates are in MNI space. $k$ = cluster size, BSR = Bootstrap ratio, DAN = Dorsal attention network, DMN = Default mode network, FPN = Frontoparietal network, VAN = Ventral attention network.

**Supplementary Table 5.** Region-specific PLS analysis of medial temporal lobe.

| Region | Hemi | k | BSR | X | Y | Z | Network |
| --- | --- | --- | --- | --- | --- | --- | --- |
| entorhinal area | R | 100 | 3.29 | 26 | 0 | -39 | MTL |
| entorhinal area | L | 612 | 4.65 | -33 | 4 | -21 | MTL |
| parahippocampal gyrus | L | 448 | 3.92 | -29 | -29 | -26 | MTL |
| entorhinal area | R | 113 | 4.21 | 29 | 6 | -26 | MTL |
| Hippocampus | L | 1076 | 4.28 | -29 | -16 | -20 | MTL |
| Hippocampus | R | 1010 | 4.33 | 12 | -9 | -17 | MTL |
| Hippocampus | L | 307 | 5.13 | -23 | -37 | 5 | MTL |

Region defined from the Neuromorphometric atlas and coordinates are in MNI space. $k$ = cluster size, BSR = Bootstrap ratio, MTL = Medial temporal lobe.

**Supplementary Table 6.** Main PLS analysis including PFC, striatum and MTL.

| Region | Hemi | k | BSR | X | Y | Z | Network |
|---|---|---|---|---|---|---|---|
| superior frontal gyrus medial segment | L | 19385 | 5.39 | -4 | 40 | 28 | DMN |
| middle frontal gyrus | R | 215 | 3.72 | 45 | 56 | -4 | FPN |
| Hippocampus | L | 165 | 3.77 | -26 | -37 | 2 | MTL |
| middle frontal gyrus | L | 229 | 3.55 | -45 | 53 | -4 | FPN |
| triangular part of the inferior frontal gyrus | L | 333 | 3.51 | -49 | 22 | -3 | DMN |
| Caudate | R | 265 | 3.38 | 16 | 16 | 5 | FPN |
| middle frontal gyrus | L | 523 | 3.61 | -51 | 35 | 20 | FPN |
| Caudate | R | 294 | 3.60 | 13 | -6 | 19 | FPN |
| middle frontal gyrus | L | 1441 | 4.07 | -48 | 6 | 39 | FPN |
| middle frontal gyrus | L | 144 | 3.21 | -29 | 58 | 19 | FPN |
| middle frontal gyrus | R | 940 | 3.69 | 43 | 19 | 28 | FPN |
| superior frontal gyrus | L | 232 | 3.94 | -24 | 48 | 36 | DMN |
| middle frontal gyrus | R | 149 | 3.34 | 48 | 9 | 40 | FPN |
| middle frontal gyrus | L | 257 | 3.27 | -27 | 37 | 44 | FPN |
| superior frontal gyrus | L | 116 | 3.43 | -26 | 10 | 65 | FPN |

Region defined from the Neuromorphometrics atlas and coordinates are in MNI space. k = cluster size, BSR = Bootstrap ratio, DMN = Default mode network, FPN = frontoparietal network, MTL. = medial temporal lobe.
